# The impact of ankle immobility on sprint cycling performance: A musculoskeletal modelling approach to para-cycling classification research

**DOI:** 10.64898/2026.12.16.774621

**Authors:** R. Ilse Boot, Maarten F. Bobbert, Ingrid Kouwijzer, Sonja de Groot, Dinant A. Kistemaker

## Abstract

Investigating the impact of impairments on cycling performance facilitates developing an evidence-based para-cycling classification system. Previously, experimental investigation of the impact of ankle immobility on cycling performance showed that the resulting decrease in ankle joint power was accompanied by an unexplained increase in hip joint power. To identify the mechanisms underlying this increase, we employed forward dynamics musculoskeletal modelling to investigate the impact of ankle immobility on sprint cycling performance, quantified by the maximal average mechanical power output (AMPO) over one crank revolution relative to that without ankle immobility. The model adequately predicted the experimental findings: cycling kinematics, muscle excitations, pedal forces, as well as relative maximal AMPO, joint AMPO and amount of muscle excitation resembled those observed experimentally. Maximal AMPO with complete ankle immobility was 95% of that without ankle immobility (1176 vs. 1239 W). This percentage originated from the complete removal of AMPO by the mono-articular ankle joint muscles (120 W decrease) and an increase in AMPO by almost all other muscles (58 W increase). The latter was due to alterations in cycling kinematics, which, by changing muscle lengths and velocities, caused a net increase in muscle AMPO of 49 W. The remainder resulted from simplifying a coordination problem: removing the only kinematic degree of freedom eliminated the need for muscle coordination, enabling increases in AMPO across all muscles. These findings support the validity of the musculoskeletal model and demonstrate its potential to simulate diverse impairments, provide mechanistic insight, and contribute to developing an evidence-based para-cycling classification system.

## Introduction

In Paralympic sports, athletes with physical, vision or intellectual impairments compete in classes based on the impact of their impairment on the ability to execute the specific tasks and activities fundamental to the relevant sport^1,2^. In para-cycling, the impact of many musculoskeletal impairments on cycling performance remains unknown^3^. Investigating the impact of impairments is challenging. Comparisons among para-athletes are complicated by unavoidably small sample sizes and highly heterogeneous groups of athletes (e.g., differences in impairment, talent, training status and equipment). The effects of certain impairments can be investigated by experimentally imposing these impairments in non-disabled athletes, but this is not feasible for the majority of impairments. To address these challenges, one may resort to a forward dynamics musculoskeletal modelling approach. In this approach, the muscle excitations of an unimpaired model are optimized for maximal sports performance. Then, a musculoskeletal impairment is modelled and the muscle excitations of this impaired model are optimized for maximal sports performance. The core idea of this approach is that the maximal performance of the impaired model relative to that of the unimpaired model is an objective measure for the impact of the impairment on sports performance. Crucial for this approach is that the musculoskeletal model is a good representation of the important characteristics of (para-)athletes. Thus, before implementing this modelling approach, the unimpaired model – and, if feasible, the impaired model – should be evaluated by comparing their findings to those of an experimental approach.

In the context of para-cycling classification, we recently experimentally investigated the impact of unilateral and bilateral ankle immobility on sprint cycling performance by imposing ankle immobility in well-trained non-disabled cyclists using ankle foot orthoses (AFOs)^4^. We found that these AFOs reduced the ankle joint range of motion (ROM) from 38° without AFO to 13° with AFO. With 1 AFO and 2 AFOs, we observed that the maximal average mechanical power output (AMPO) over one crank revolution relative to that without AFOs was 96% and 91%, respectively. Furthermore, we observed an increase in hip joint AMPO with ankle immobilization. Consequently, the reduction in maximal AMPO with ankle immobilization was smaller than the reduction in ankle joint AMPO. As the experimental data do not give access to individual muscle forces and contraction velocities, the origin of this increase in hip joint AMPO remained unknown. Hence, the mechanism underlying the observed impact of ankle immobility on cycling performance remains insufficiently understood.

There are two mechanisms that potentially underlie the impact of ankle immobility on cycling performance. The first mechanism involves alterations in cycling kinematics when immobilizing the ankle joint. These alterations inevitably cause changes in muscle-tendon-complex (MTC) length and velocity^5^. Since muscle power depends on the MTC length and velocity^6^, alterations in cycling kinematics will impact cycling performance. For example, the MTC velocity of the mono-articular ankle joint muscles reduces to (almost) zero with ankle immobilization, causing a (near-)complete loss of muscle AMPO and, as can be determined experimentally, ankle joint AMPO. Perhaps the alterations in cycling kinematics increased the AMPO generated by other muscles, which could explain the experimentally observed increase in hip joint AMPO.

The second potential mechanism involves alterations in muscle excitation due to simplification of the coordination problem. With a mobile ankle, muscle forces affect both skeletal motion and AMPO, such that muscle excitation must be coordinated to generate favourable cycling kinematics that enable maximal AMPO. Complete ankle immobilization removes the only kinematic degree of freedom (DOF) within the leg during cycling. Consequently, ankle motion is mechanically constrained and can no longer be altered by muscle forces. As a result, with complete ankle immobility, muscles can be exploited maximally to achieve maximal AMPO given the imposed cycling kinematics. Therefore, simplifying the coordination problem has the potential to explain the increased hip joint AMPO observed experimentally.

In a previous forward dynamics musculoskeletal modelling study^7^, the simplification of the coordination problem has been argued to explain the impact of complete ankle immobility on maximal AMPO during functional electrical stimulation (FES) cycling. Specifically, simplifying the coordination problem enabled an increase in the amount of muscle excitation for all muscles spanning the knee and/or hip joint, resulting in an increased AMPO by these muscles^7^. It remains unknown whether simplifying the coordination problem explains the increased hip joint AMPO observed in our experimental study, as we did not identify alterations in the amount of muscle excitation for m. vastus medialis (VAS) and m. biceps femoris caput longum (HAMb) using EMG analysis^4^. Furthermore, the findings for the FES cycling model were quantitatively drastically different from the findings of our experimental study; for the FES cycling model, relative maximal AMPO *increased* to 111% with complete bilateral ankle immobilization^7^. It is unclear whether the latter may be explained by differences between FES cycling and (para-)cycling, as FES cycling was performed with weak leg muscles (17% of a non-disabled model), at low cadence (45 rpm), and in a recumbent position (seat tube angle: 170°), among other differences. A modelling approach in the context of para-cycling seems warranted to provide insight into the mechanism underlying the impact of ankle immobility on sprint cycling performance observed in our experimental study.

Here, we employed a modelling approach to investigate the impact of ankle immobility on sprint cycling performance, quantified by the maximal AMPO relative to that without ankle immobility. To evaluate the potential application of this modelling approach to para-cycling classification, the first research question was: can a forward dynamics musculoskeletal cycling model adequately predict experimental cycling? After showing that the model was indeed adequately predicting the experimental findings, we addressed the second research question: what is the mechanism underlying the impact of ankle immobility on cycling performance? We specifically aimed to identify the individual effects of 1) alterations in cycling kinematics and 2) alterations in muscle excitation due to simplifying the coordination problem.

## Methods

### Design

To answer the first research question, we used three models: a model with full ankle mobility (FULL-MOB), a model with AFO-imposed ankle immobility (AFO-IMMOB), and a model with complete ankle immobility (FULL-IMMOB). We compared the findings from this modelling approach to those of our previously performed experimental approach^4^ (see Fig. 1).

**Figure 1.**
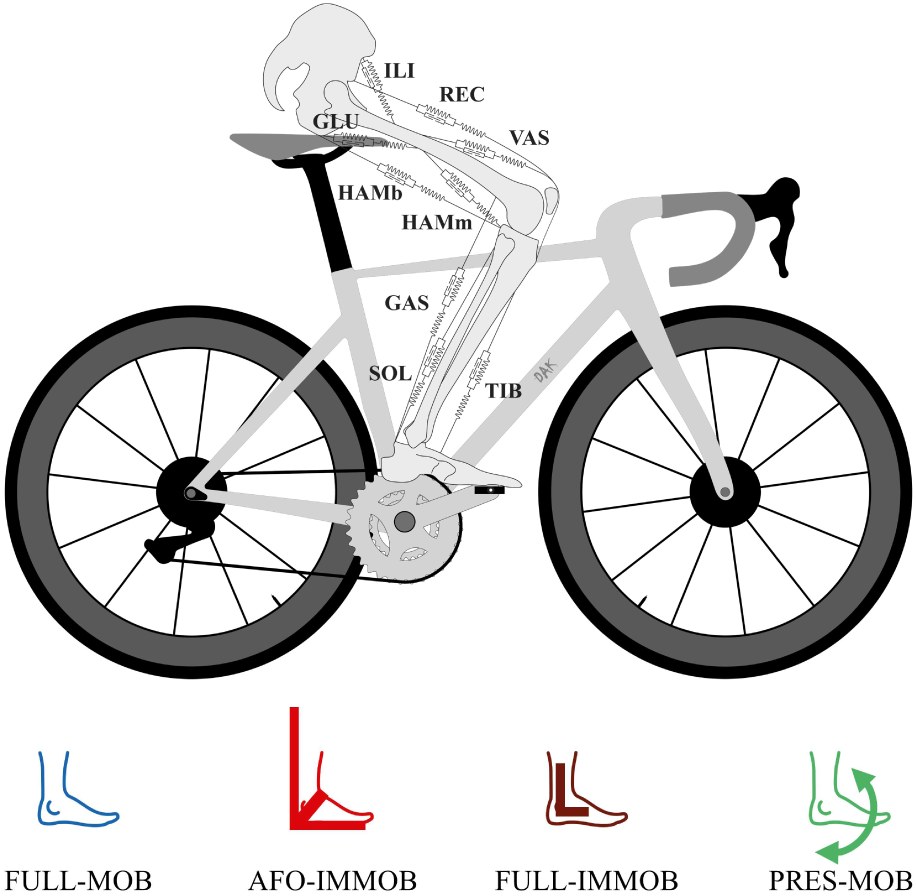
Musculoskeletal models. Each model was made from the same forward dynamics musculoskeletal cycling model, consisting of five segments (representing the crank, foot, shank, thigh and trunk) and nine muscle models (representing m. iliopsoas (ILI), m. gluteus maximus (GLU), m. rectus femoris (REC), the bi-articular hamstring (HAMb), the mono-articular hamstring (HAMm), mm. vastii (VAS), m. gastrocnemius (GAS), m. soleus (SOL), and m. tibialis anterior (TIB)). The investigated models were a model with full ankle mobility (FULL-MOB), a model with AFO-imposed ankle immobility (AFO-IMMOB), a model with complete ankle immobility (FULL-IMMOB), and a model with prescribed ankle mobility (PRES-MOB; see text for detailed descriptions).

To answer the second research question, we used the three models mentioned above as well as one additional model. In this additional model, the simulated cycling kinematics for FULL-MOB were mechanically prescribed. Hence, we will refer to this model as the model with prescribed ankle mobility (PRES-MOB; see Fig. 1). The only difference between this model and FULL-MOB is the number of kinematic DOF: PRES-MOB has no DOF, whereas FULL-MOB has 1 DOF. This means that, in contrast with FULL-MOB, there is no longer a coordination problem in PRES-MOB. As the cycling kinematics are identical, comparing the outcomes of these two models identified the isolated effect of simplifying the coordination problem. Since FULL-IMMOB has a simplified coordination problem but different cycling kinematics, comparing the outcomes of FULL-IMMOB to those of PRES-MOB identified the isolated effect of altering the cycling kinematics with complete ankle immobilization. Hence, using these three models enabled the identification of the individual effects of alterations in cycling kinematics and alterations in muscle excitation due to simplifying the coordination problem with complete ankle immobility. The findings obtained with this analysis as well as the findings from AFO-IMMOB were then used to unravel the mechanism underlying the impact of AFO-imposed ankle immobility on cycling performance observed experimentally.

### Musculoskeletal models

#### Model with full ankle mobility (FULL-MOB)

For the model with full ankle mobility (FULL-MOB), a previously described two-dimensional musculoskeletal cycling model was used^8^ (which was based on earlier work^9,10^). In short, this model comprised five rigid segments (representing crank, foot, shank, thigh and trunk) interconnected by frictionless hinge joints and driven by nine Hill-type MTC actuators (from now on referred to as muscles; representing m. iliopsoas (ILI), m. gluteus maximus (GLU), m. rectus femoris (REC), the bi-articular hamstring (HAMb), the mono-articular hamstring (HAMm), mm. vastii (VAS), m. gastrocnemius (GAS), m. soleus (SOL), and m. tibialis anterior (TIB); see Fig. 1). Each muscle consisted of a contractile element (CE) and a series elastic element (SE). Muscle dynamics were modelled with the neural input to the muscle (STIM) as only independent input and force as output. Muscle dynamics consisted of activation dynamics^11,12^ (describing the relation between STIM and active state (q, the relative amount of calcium bound to troponinC)^13^) and contraction dynamics (describing the relation between q, and the length, velocity and force of CE). The muscle-skeletal interaction was modelled by relating the MTC length and the muscle’s moment arm(s) with the corresponding joint angle(s)^5^. The equations of motion for the skeletal dynamics (with net joint moment as input and segment angular accelerations as output) were derived using a Newton-Euler approach^14^. The position of the bottom bracket, hip joint and trunk angle were fixed. In addition, the crank angular velocity was set to be constant, which models isokinetic cycling. Isokinetic cycling mechanically decouples both legs, and by assuming left-right symmetry, two-legged cycling can be obtained from this one-legged cycling model.

To enable comparisons between the modelling and previously performed experimental approach^4^, skeletal parameters were scaled to the participants of the experimental approach. Specifically, body mass and segment lengths were set to the median values across participants. The mass, location of centre of mass (COM) and moment of inertia relative to COM of each segment were then determined from these median values and the relative segment parameters used in the experimental approach. In addition, we assumed that the location of the force-length relationship is such that each muscle is active around its optimal CE length^15^. Hence, we optimized each muscle’s A0 (a parameter that shifts the force-length relationship along the joint angle(s)) for maximal AMPO (see Optimization procedure). Bicycle settings were set to the median values across participants and conditions observed in the experimental approach. Specifically, cadence was set to 119 rpm, and horizontal and vertical saddle position (here and in the experimental approach equal to the hip joint position) were set to -0.21 m and 0.81 m relative to the bottom bracket, respectively^4^.

#### Model with AFO-imposed ankle immobility (AFO-IMMOB)

We modelled an AFO and added this to FULL-MOB to create the model with AFO-imposed ankle immobility (AFO-IMMOB). The AFO was modelled as a non-linear spring-damper system, using the following equations:

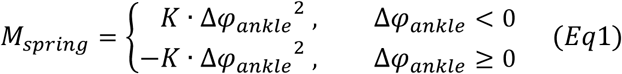

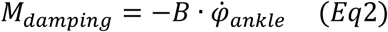

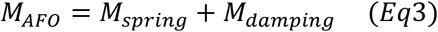

Here, *K* [Nm·rad^-2^] and *B* [Nm·s·rad^-1^] are the stiffness and damping coefficient, respectively. Δ*φ_ankle_* [rad] is the difference between the current ankle joint angle and the reference ankle joint angle. For example, a Δ*φ_ankle_* greater than zero indicates plantarflexion relative to the reference angle, causing *M_spring_* to produce a dorsiflexion moment (here defined as a negative moment). To enable comparisons with the experimental approach, we set the reference angle to the median ankle joint angle across participants when wearing an AFO, equalling 123° (see Fig. 2 for ankle joint angle definition)^4^.

**Figure 2.**
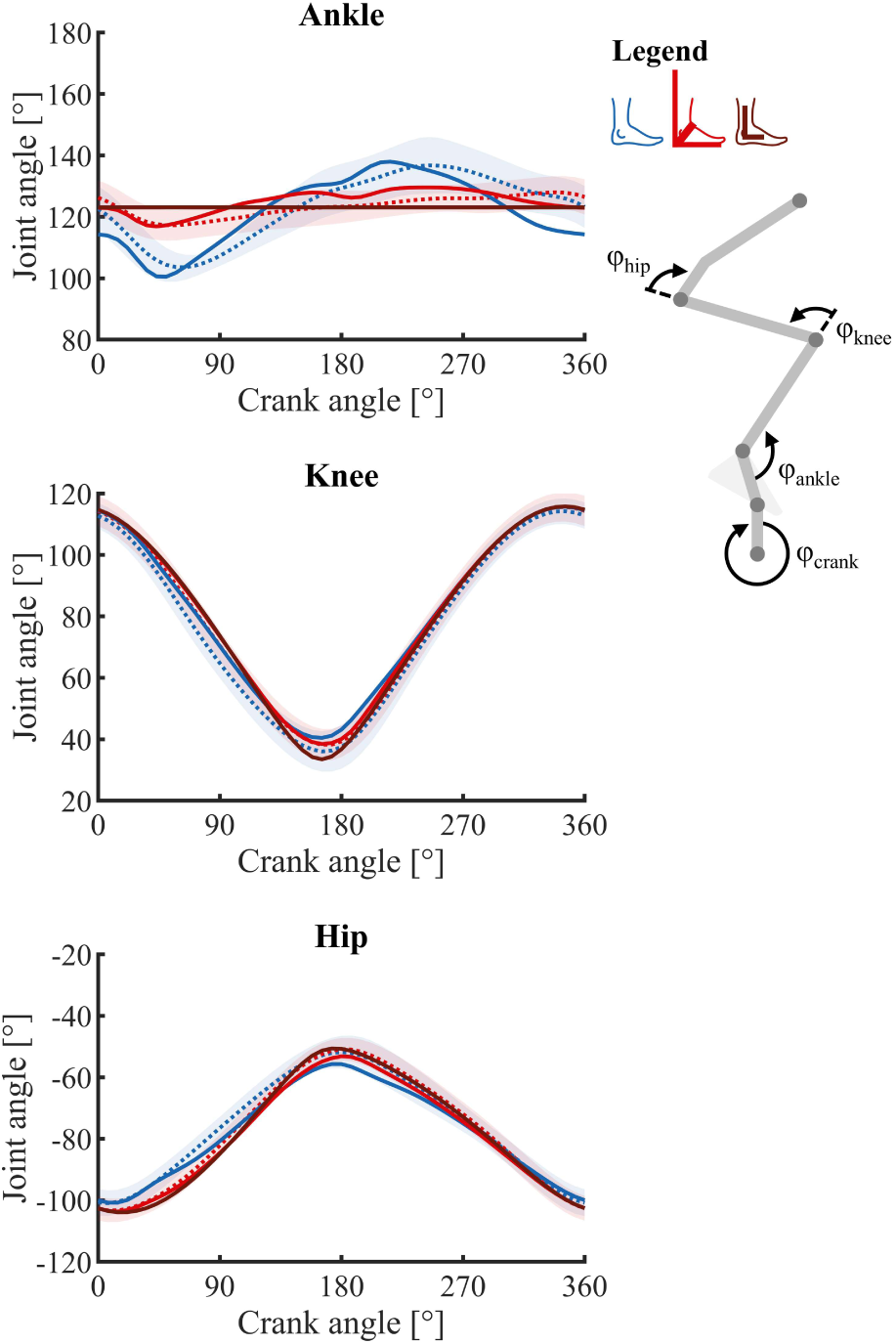
Ankle, knee and hip joint angles against crank angle. The model findings are represented by the solid lines. The dotted lines with contours represent the mean and standard deviation (SD) across participants of the previously performed experimental approach for the conditions without AFOs (blue) and with 2 AFOs (red)^4^.

Based on the relationship between the damping coefficient and stiffness in a linear second-order system, we made *B* proportional to the square root of the stiffness (*S*) of the AFO:

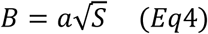

The (exact) stiffness of the AFO can be calculated as:

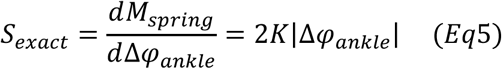

To enable optimizations via optimal control (see Optimization procedure), we instead used a smooth estimate for the stiffness:

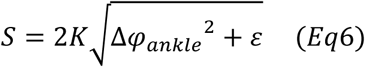

Here, we set *ε* to an arbitrary low value of 10^-8^.

Note that *B* changes as a function of ankle joint angle; the damping of the AFO increases as the ankle joint deviates more from the reference angle. We ranged *K* from 500 to 1500 with steps of 100 Nm·rad^-2^ and set *a* at 0.5, 1.0 and 1.5 kg^1/2^·m. We selected the combination of *K* and *a* that provided the closest match between the ankle joint ROM for AFO-IMMOB and the median ankle joint ROM across participants when wearing an AFO^4^, equalling 13°.

#### Model with complete ankle immobility (FULL-IMMOB)

We made the model with complete ankle immobility (FULL-IMMOB) by imposing complete ankle immobility to FULL-MOB. Since cycling with complete ankle immobility has no kinematic DOF, we modelled complete ankle immobility by mechanically imposing the segment angles calculated given the crank angle, immobilized ankle joint angle and position of the hip joint. Notably, this did not require the addition of an AFO to this model. Also note that this is a mechanical constraint, as opposed to a task constraint. Hence, a constant ankle joint angle was enforced mechanically, rather than maintained through muscle coordination. To enable comparisons with the experimental approach, the ankle joint was immobilized in the median ankle joint angle across participants when wearing an AFO, equalling 123° (see Fig. 2 for ankle joint angle definition)^4^.

#### Model with prescribed ankle mobility (PRES-MOB)

To create the model with prescribed ankle mobility (PRES-MOB), the optimal segment angles for FULL-MOB were mechanically imposed. This was done using the same approach as for FULL-IMMOB.

### Optimization procedure

For FULL-MOB, STIM(t) for the nine muscles together with the nine A0’s were optimized for maximal AMPO over one full crank revolution. To prevent A0 from reaching unphysiological values, we constrained A0 to be within 90-110% of the original A0^8^. The A0’s for all other models were set to the optimal A0’s for FULL-MOB. In FULL-IMMOB, the mono-articular ankle joint muscles (TIB and SOL) cannot generate power and thereby cannot contribute to maximal AMPO. We therefore set their STIM(t) to zero. For FULL-IMMOB, we thus optimized STIM(t) of the remaining seven muscles for maximal AMPO over one full revolution. For AFO-IMMOB and PRES-MOB, we optimized STIM(t) of all nine muscles for maximal AMPO over one full revolution. For all optimizations, all states and inputs of the models were constrained to be fully periodic. To identify STIM(t) (and A0), we used a direct collocation approach^16^, similar to previously described^8^. This approach was implemented in CasADi (version: 3.7.2^17^; CasADi was embedded in MATLAB, version: R2024a; MathWorks, Natick, MA, USA) and the resulting nonlinear programming problem was solved using interior point optimizer (IPOPT). To verify whether the chosen number of collocation points adequately captured the musculoskeletal dynamics, we conducted forward simulations using the optimal solution of STIM(t) (and A0) and the initial states of the model. To reduce the risk of converging to a local minimum, we ran ten optimizations for each model starting from different random initial guesses. The solution with the highest maximal AMPO was selected for further analysis.

### Analysis of simulation results

To answer the first research question, we evaluated the model predictions by investigating whether the cycling kinematics, muscle excitations and pedal forces of FULL-MOB and AFO-IMMOB fell within the standard deviation (SD) observed experimentally for the conditions without AFOs and with 2 AFOs, respectively. To provide an indication for the adequacy of the predictions by FULL-IMMOB, we compared its findings to those of the other models.

In the experiments, we had used surface-EMG to provide information about muscle excitation^4^. Physiologically, muscle excitation follows from neural excitation and precedes the activation dynamics^18^. The model lacks a variable for muscle excitation. In the model, STIM (which represents the neural input to the muscles) is the input for the activation dynamics. We therefore compared the muscle excitation determined experimentally with STIM in the models. Two factors should be considered when comparing STIM with muscle excitation: 1) STIM precedes muscle excitation, and 2) STIM is an input that can change instantaneously, whereas muscle excitation has inherent dynamics and therefore cannot change instantaneously.

Pedal forces are an important indicator to evaluate the adequacy of the model predictions, more so than cycling kinematics. The reason for this is that cycling (and, in particular, cycling with ankle immobility) only has a (very) limited amount of kinematic DOF. Therefore, closely matching cycling kinematics between the models and experiments is hardly informative of the adequacy of the model predictions. Pedal forces, however, arise directly from coordinated muscle forces and are therefore a more discriminative measure to evaluate the model predictions.

In addition to the comparisons described above, we determined the maximal AMPO, individual joint AMPO and amount of muscle excitation (quantified by the integral of muscle excitation with respect to crank angle) for AFO-IMMOB relative to FULL-MOB and compared these to those of the experimental approach for 2 AFOs relative to without AFOs. Specifically, we investigated whether these model predictions fell within the median, inter-quartile-range (IQR) or range observed experimentally. We additionally determined the muscle AMPO for AFO-IMMOB relative to FULL-MOB. All variables were also determined for FULL-IMMOB relative to FULL-MOB to provide an indication of the adequacy of the predictions by FULL-IMMOB.

To answer the second research question, we determined the maximal AMPO, joint AMPO, muscle AMPO, and the amount of muscle excitation for PRES-MOB. To identify the individual effects of altering the cycling kinematics and simplifying the coordination problem upon complete ankle immobilization, these variables for PRES-MOB were compared to those of FULL-IMMOB and FULL-MOB, respectively. To identify the mechanism underlying the impact of wearing AFOs on cycling performance, we then compared the findings for AFO-IMMOB with those of FULL-IMMOB.

## Results

### Model parameters and convergence

Table 1 shows the skeletal parameters identified based on the experimental approach performed previously, as well as the optimal A0 for each muscle. For the AFO parameters, we found that the combination of *K* being 600 Nm·rad^-2^ and *a* being 1.0 kg^1/2^·m provided the best correspondence between the ankle joint ROM for AFO-IMMOB and the median ankle joint ROM across participants when wearing an AFO. For AFO-IMMOB, the ankle joint ROM was 13°, differing by <1° from the experimentally observed value. We found that 50 collocation points were enough to adequately capture the musculoskeletal dynamics. It is unlikely that the models converged to a local minimum: for FULL-MOB, AFO-IMMOB, FULL-IMMOB and PRES-MOB, the maximal AMPO of the solution with the second highest maximal AMPO was <1% lower than that of the selected solution with the highest maximal AMPO. Animations of the cycling kinematics, pedal forces and STIM of the selected solution for all four models can be found online (see Supplementary Material; Animation of cycling kinematics, pedal forces and STIM).

**Table 1.** Musculoskeletal parameters.

|  | **Crank** | **Foot** | **Shank** | **Thigh** |  |  |  |  |  |
|---|---|---|---|---|---|---|---|---|---|
| Length [m] | 0.1725 | 0.1904 | 0.4461 | 0.4506 |  |  |  |  |  |
| Mass [kg] | 0.2000 | 1.1534 | 3.3022 | 7.9000 |  |  |  |  |  |
| Location of COM [m] | 0.0862 | 0.1385 | 0.2533 | 0.2555 |  |  |  |  |  |
| Moment of inertia relative to COM [kg·m<sup>2</sup>] | 0.0010 | 0.0124 | 0.0602 | 0.1682 |  |  |  |  |  |
|  | **ILI** | **GLU** | **REC** | **HAMb** | **HAMm** | **VAS** | **GAS** | **SOL** | **TIB** |
| A0 [m] | 0.2729 | 0.2664 | 0.4161 | 0.4141 | 0.3486 | 0.1918 | 0.4114 | 0.2469 | 0.4508 |

Skeletal parameters and A0 of the forward dynamics musculoskeletal cycling model. Skeletal parameters were identified based on the results of the experimental approach employed previously<sup>4</sup>. COM, centre of mass; ILI, m. iliopsoas; GLU, m. gluteus maximus; REC, m. rectus femoris; HAMb, m. the bi-articular hamstring; HAMm, m. the mono-articular hamstring; VAS, mm. vastii; GAS, m. gastrocnemius; SOL, m. soleus; TIB, m. tibialis anterior.

### Can a forward dynamics musculoskeletal cycling model adequately predict experimental cycling?

#### Cycling kinematics

Fig. 2 shows the ankle, knee and hip joint angles for FULL-MOB, AFO-IMMOB, and FULL-IMMOB, as well as the mean and SD joint angles observed experimentally for cycling without AFOs and with 2 AFOs. Overall, the joint angles for FULL-MOB and AFO-IMMOB fell within the experimental SD observed in the without AFOs and with 2 AFOs conditions, respectively. The findings for FULL-IMMOB were similar, with slightly larger knee and hip joint angle excursions due to the fixed ankle joint angle. Thus, the models showed good agreement with the experimentally observed cycling kinematics.

#### STIM versus EMG-derived muscle excitations

The STIM from the models and EMG-derived muscle excitations from the experiments for VAS, HAMb, TIB and SOL are shown in Fig. 3. Because of the physiological differences between STIM and muscle excitation, STIM for FULL-MOB and AFO-IMMOB generally did not fall within the experimental SD for the muscle excitations without AFOs and with 2 AFOs, respectively. When considering these physiological differences (see Methods), the model’s STIM matched the experimental muscle excitations; STIM was maximal before or at the peak in muscle excitation. This also applied to FULL-IMMOB, which showed a similar STIM for VAS and HAMb as found for FULL-MOB and AFO-IMMOB. Note that STIM for TIB and SOL was imposed to be zero in FULL-IMMOB. Overall, the models adequately predicted the experimental muscle excitations.

**Figure 3.**
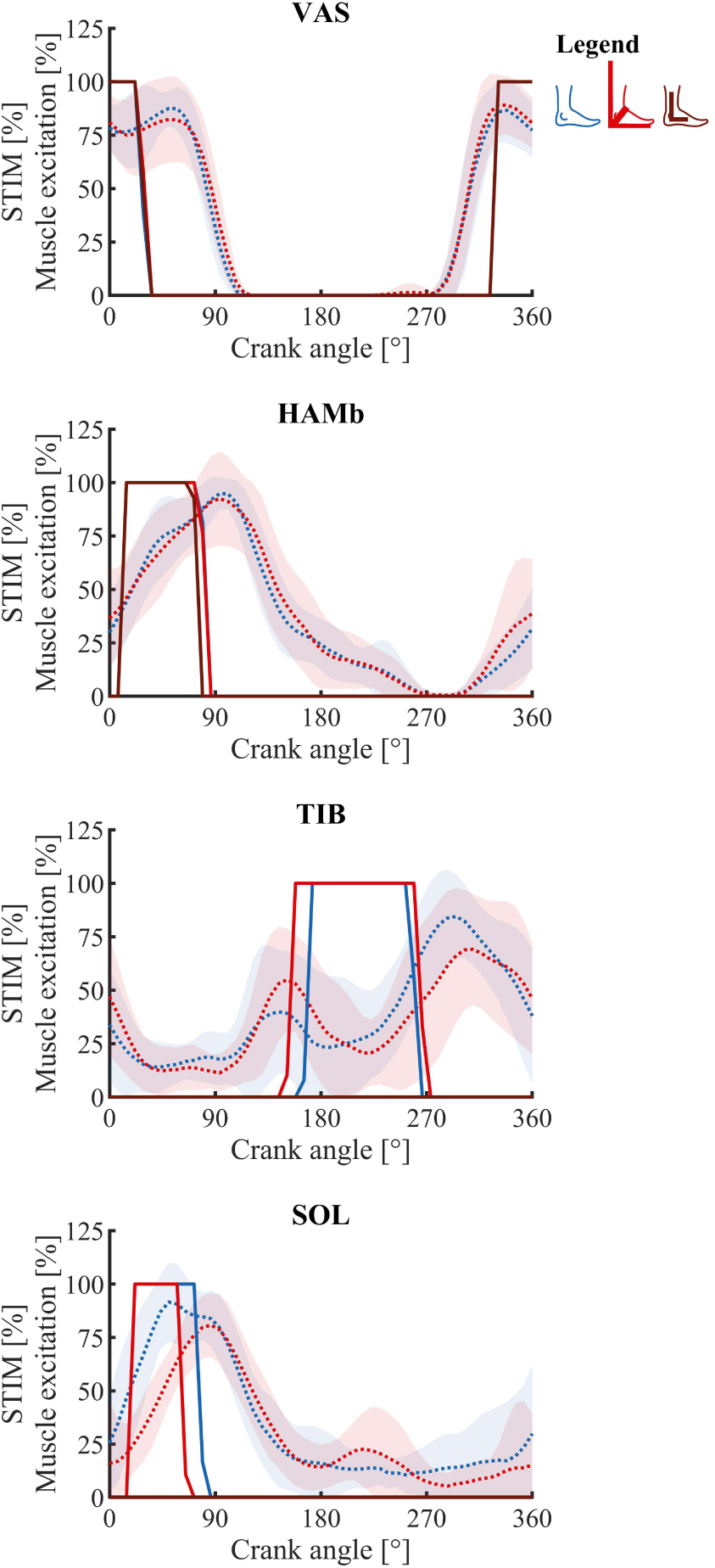
STIM and muscle excitations against crank angle for VAS, HAMb, TIB and SOL. The model’s STIM is represented by the solid lines. The dotted lines with contours represent the mean and standard deviation (SD) in EMG-derived muscle excitations across participants of the previously performed experimental approach for the conditions without AFOs (blue) and with 2 AFOs (red)^4^. VAS, mm. vastii; HAMb, the bi-articular hamstring; TIB, m. tibialis anterior; SOL, m. soleus.

#### Pedal forces

Fig. 4 shows the tangential and radial pedal forces for the models and experiments. Generally, the pedal forces for FULL-MOB and AFO-IMMOB fell within the SD of the experiments for without AFOs and with 2 AFOs, respectively. The pedal forces for FULL-IMMOB were generally similar to those for FULL-MOB and AFO-IMMOB. Differences between the models and experiments were most pronounced in the tangential and radial pedal forces around 40° and the radial pedal forces around 165° (especially for FULL-IMMOB). These differences may be explained by participants potentially preventing high radial pedal forces when mechanical power output is limited^8,10^. For FULL-IMMOB, we found that the peak in radial pedal force around 165° was caused by the imposed kinematics. With the selected saddle position and immobilized ankle joint angle, the knee joint accelerates quickly from extending to flexing (see Fig. 2), causing rapid changes in kinetic energy (see Fig. S1) which translate to a peak in radial pedal force around 165° (see Fig. S2). Slightly lowering the saddle height (see Fig. S3) or immobilizing the ankle joint in a slightly more plantarflexed position (see Fig. S4) greatly reduced this peak. We note that this peak would not occur during real cycling with complete ankle immobility. Unlike the model, which represents the leg as rigid segments interconnected by hinge joints, the human leg retains DOF even when the ankle is completely immobilized (e.g., displacing the hip joint). These DOF help prevent large changes in kinetic energy and, by that, large peaks in pedal force. Since we constrained cycling to be periodic, the net changes in kinetic (and potential) energy over the revolution are zero. Therefore, despite its large magnitude, the peak in radial pedal force did not affect the maximal AMPO, joint AMPO or muscle AMPO delivered by the model. All in all, we are confident that FULL-MOB, AFO-IMMOB and FULL-IMMOB adequately captured the important characteristics of real cycling.

**Figure 4.**
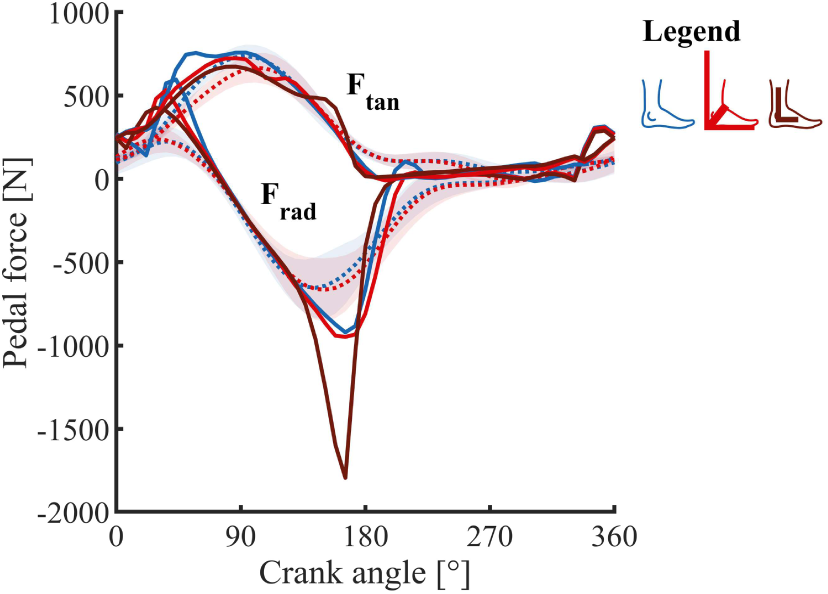
Tangential (F_tan_) and radial (F_rad_) pedal forces against crank angle. The model findings are represented by the solid lines. The dotted lines with contours represent the mean and standard deviation (SD) across participants of the previously performed experimental approach for the conditions without AFOs (blue) and with 2 AFOs (red)^4^.

#### AMPO and amount of muscle excitation

Table 2 shows the relative maximal AMPO, joint AMPO and amount of muscle excitation for the modelling and experimental approach. All model variables for AFO-IMMOB relative to FULL-MOB fell within the IQR or range observed experimentally for 2 AFOs relative to without AFOs. Similar to observed experimentally, immobilizing the ankle joint with AFO in the model drastically decreased ankle joint AMPO while knee and hip joint AMPO increased (see also Fig. 5). This resulted in a decrease in maximal AMPO with wearing AFOs similar to observed experimentally. The variables for FULL-IMMOB relative to FULL-MOB were in line with those for AFO-IMMOB relative to FULL-MOB. Note that the (relative) ankle joint AMPO with FULL-IMMOB equals zero, because of the zero ankle joint angular velocity. The amount of muscle excitation for TIB and SOL equals zero, because their STIM was imposed to be zero. Overall, the modelling approach adequately predicted the impact of ankle immobility on maximal AMPO, joint AMPO and the amount of muscle excitation.

**Figure 5.**
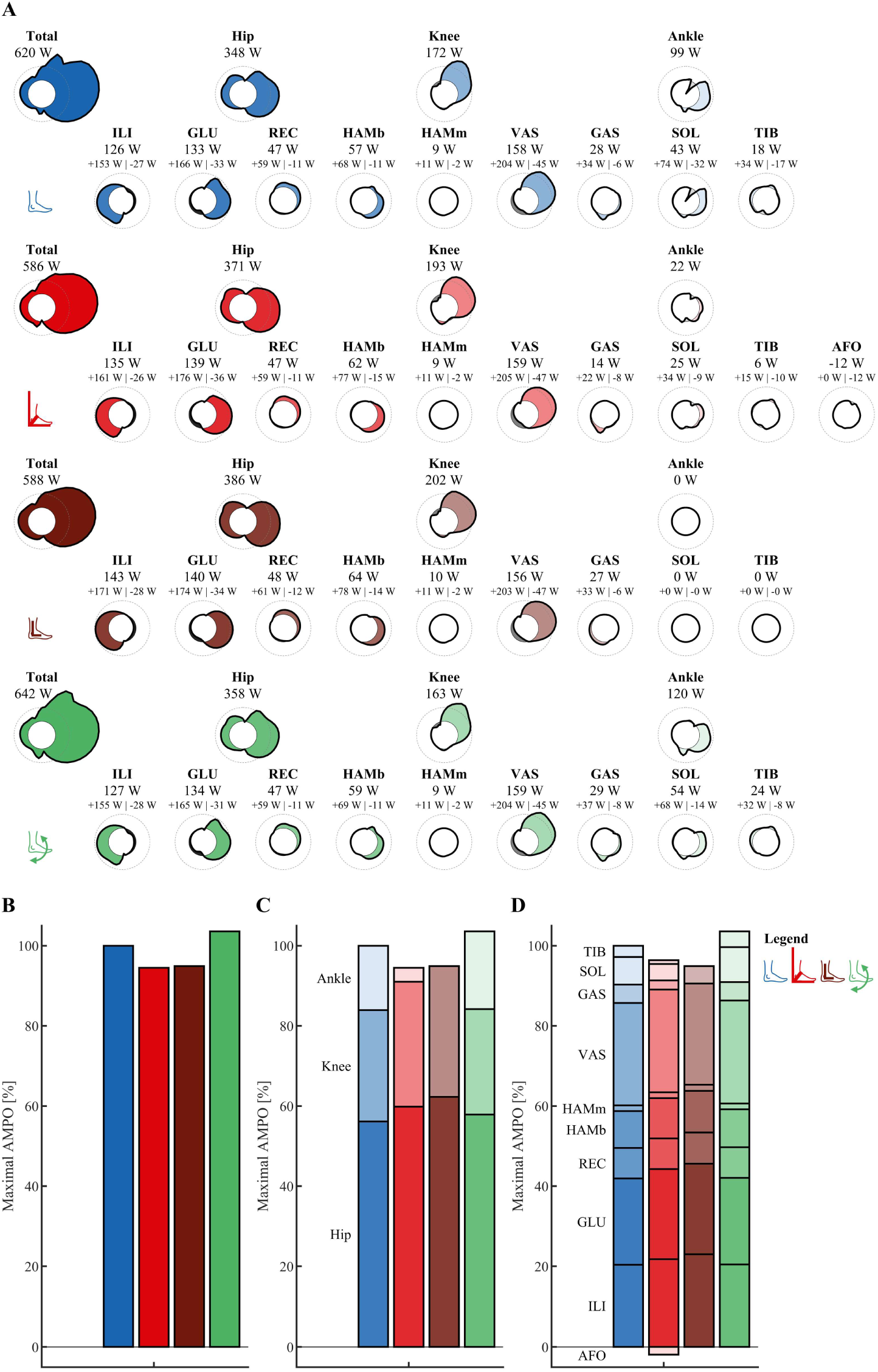
The impact of ankle immobility on maximal AMPO, joint AMPO and muscle AMPO. (A) The total mechanical power output, the mechanical power output around the individual joints, and that generated by the individual muscles (and AFO). Thin black circles represent 0 W. Dashed grey circles represent 500 W. Bold black lines with coloured fillings represent positive power, those with greyed fillings represent negative power. Values indicate the AMPO for one leg. (Multiply these variables by two to get the values for two-legged cycling.) The positive and negative muscle AMPO is also shown. (B) Maximal AMPO relative to that with full ankle mobility (FULL-MOB). (C) The relative contributions of the individual joints to maximal AMPO. (D) The relative contributions of the individual muscles (and AFO) to maximal AMPO. AMPO, average mechanical power output; AFO, ankle foot orthosis.

**Table 2.**
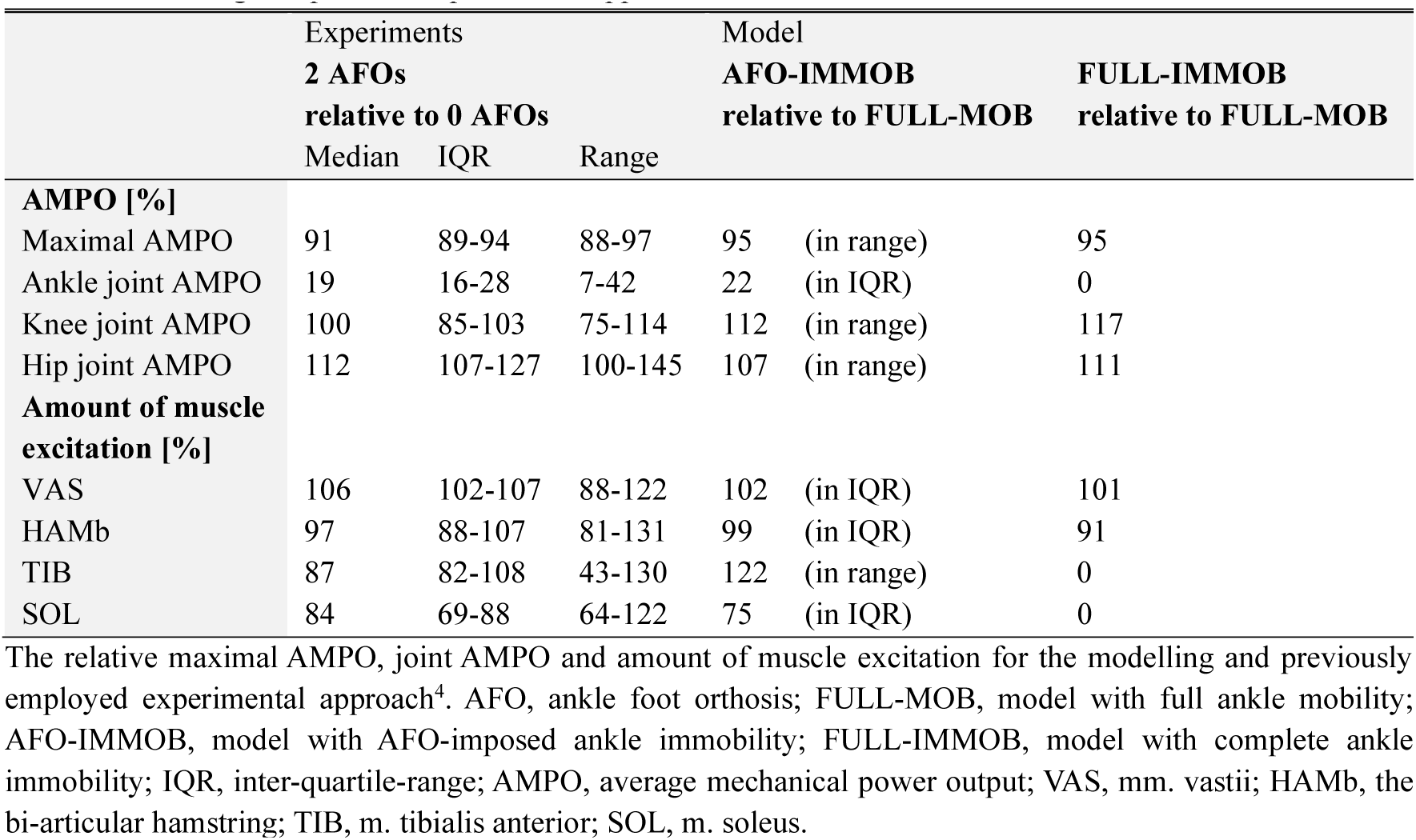
Modelling compared to experimental approach.

|  | Experiments |  |  | Model |  |  |
|  | **2 AFOs<br>relative to 0 AFOs** |  |  | **AFO-IMMOB<br>relative to FULL-MOB** |  | **FULL-IMMOB<br>relative to FULL-MOB** |
|  | Median | IQR | Range |  |  |  |
|---|---|---|---|---|---|---|
| **AMPO [%]** |  |  |  |  |  |  |
| Maximal AMPO | 91 | 89-94 | 88-97 | 95 | (in range) | 95 |
| Ankle joint AMPO | 19 | 16-28 | 7-42 | 22 | (in IQR) | 0 |
| Knee joint AMPO | 100 | 85-103 | 75-114 | 112 | (in range) | 117 |
| Hip joint AMPO | 112 | 107-127 | 100-145 | 107 | (in range) | 111 |
| **Amount of muscle excitation [%]** |  |  |  |  |  |  |
| VAS | 106 | 102-107 | 88-122 | 102 | (in IQR) | 101 |
| HAMb | 97 | 88-107 | 81-131 | 99 | (in IQR) | 91 |
| TIB | 87 | 82-108 | 43-130 | 122 | (in range) | 0 |
| SOL | 84 | 69-88 | 64-122 | 75 | (in IQR) | 0 |

The relative maximal AMPO, joint AMPO and amount of muscle excitation for the modelling and previously employed experimental approach<sup>4</sup>. AFO, ankle foot orthosis; FULL-MOB, model with full ankle mobility; AFO-IMMOB, model with AFO-imposed ankle immobility; FULL-IMMOB, model with complete ankle immobility; IQR, inter-quartile-range; AMPO, average mechanical power output; VAS, mm. vastii; HAMb, the bi-articular hamstring; TIB, m. tibialis anterior; SOL, m. soleus.

### What is the mechanism underlying the impact of ankle immobility on cycling performance?

#### The effect of alterations in cycling kinematics with complete ankle immobility

By comparing FULL-IMMOB to PRES-MOB, we found that only changing the cycling kinematics with complete ankle immobilization had heterogeneous effects on muscle AMPO (see Fig. 5). It most noticeably caused the complete removal of AMPO by the mono-articular ankle joint muscles (TIB and SOL) and the substantial increase in AMPO by ILI.

#### The effect of simplifying the coordination problem with complete ankle immobility

By comparing PRES-MOB to FULL-MOB, we found that simplifying the coordination problem with complete ankle immobilization (slightly) increased the AMPO generated by all muscles, especially that generated by the mono-articular ankle joint muscles (see Fig. 5). These increases in muscle AMPO did not necessarily coincide with increases in the amount of muscle excitation; in fact, the amount of muscle excitation decreased for TIB, SOL, VAS, HAMm and GLU (see Fig. S5).

#### The impact of AFO-imposed ankle immobility versus complete ankle immobility

By comparing AFO-IMMOB to FULL-IMMOB, we found that the maximal AMPO with AFO-imposed ankle immobility and with complete ankle immobility was nearly identical: both 95% relative to FULL-MOB (see Fig. 5). For both AFO-IMMOB and FULL-IMMOB, ankle joint AMPO decreased while knee and hip joint AMPO increased upon ankle immobilization. Similarly, the AMPO by the mono-articular as well as bi-articular ankle joint muscles decreased while the AMPO of all the other muscles increased (except that of VAS for FULL-IMMOB). Hence, the decrease in maximal AMPO with ankle immobilization was less than the decrease in AMPO by the muscles spanning the ankle joint, due to increases in AMPO by the muscles spanning the knee and/or hip joint.

The changes in joint and muscle AMPO were larger for FULL-IMMOB than for AFO-IMMOB (except for GAS). The further loss in AMPO by the mono-articular ankle joint muscles for FULL-IMMOB compared to AFO-IMMOB was larger than the further increase in AMPO by the other muscles. This caused the total muscle AMPO for FULL-IMMOB to be smaller than for AFO-IMMOB. However, this was offset by the negative AMPO generated by the AFO in AFO-IMMOB, resulting in the nearly identical maximal AMPO.

## Discussion

Here, we employed a modelling approach to investigate the impact of ankle immobility on sprint cycling performance, quantified by the maximal AMPO relative to that without ankle immobility. We aimed to answer two research questions, which are addressed below (see also Fig. 6).

**Figure 6.**
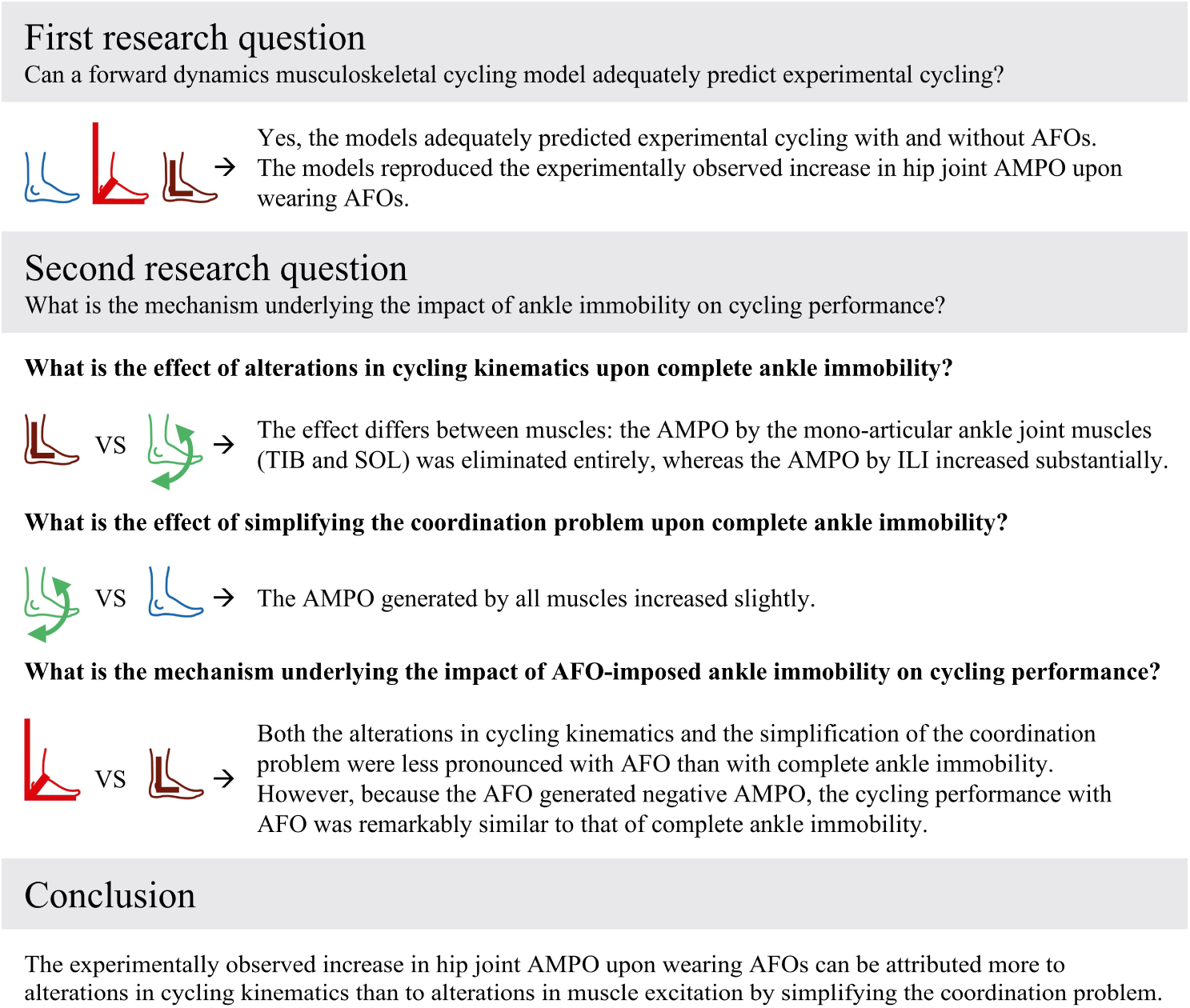
Study overview. We found that the models gave adequate predictions of experimental cycling and provided insights into the mechanism underlying the experimentally observed increase in hip joint AMPO upon ankle immobilization.

### Can a forward dynamics musculoskeletal cycling model adequately predict experimental cycling?

In short: yes, the models successfully reproduced the experimental findings. FULL-MOB and AFO-IMMOB were capable of adequately predicting the cycling kinematics, muscle excitations and pedal forces from the experimental approach for the conditions without AFOs and with 2 AFOs, respectively. Furthermore, the maximal AMPO, joint AMPO and amount of muscle excitation of AFO-IMMOB relative to FULL-MOB were similar to those observed experimentally for 2 AFOs relative to without AFOs. The predictions of FULL-IMMOB cannot be compared to the experimental conditions directly, but were in line with those of FULL-MOB and AFO-IMMOB. Overall, the modelling approach adequately represented the important characteristics of (para-)cycling and adequately predicted the impact of ankle immobility on sprint cycling performance.

In the models, we imposed isokinetic cycling. For reasons explained elsewhere^8,10^, isokinetic cycling is an appropriate assumption for sprint cycling. Regarding the impact of unilateral ankle immobility on sprint cycling performance, isokinetic cycling implies that this impact is exactly half that of bilateral ankle immobility. Accordingly, in the modelling approach, maximal AMPO with 1 AFO (combining AFO-IMMOB with FULL-MOB) relative to bilateral ankle mobility (combining FULL-MOB with FULL-MOB) is 97%. This is in accordance with the experimental approach, where we found that the impact of wearing 1 AFO was approximately half the impact of wearing 2 AFOs on sprint cycling performance. Maximal AMPO for 1 AFO and 2 AFOs relative to without AFOs was 96% and 91%, respectively^4^. Furthermore, the relative maximal AMPO, joint AMPO and amount of muscle excitation for 1 AFO obtained with this modelling approach all fell within the IQR or range observed experimentally (see Table S1). Overall, these findings support the use of this modelling approach to investigate the impact of unilateral and bilateral musculoskeletal impairments on sprint cycling performance. This modelling approach therefore represents a valuable tool for developing an evidence-based para-cycling classification system.

### What is the mechanism underlying the impact of ankle immobility on cycling performance?

In the experimental approach that we employed previously, we were unable to explain the increased hip joint AMPO with ankle immobilization^4^. In the current modelling approach, we observed similar increases in knee and hip joint AMPO, which were caused by increases in AMPO of almost all the muscles spanning the knee and/or hip joint. With the addition of PRES-MOB, we were able to identify the individual effects of 1) alterations in cycling kinematics and 2) alterations in muscle excitation due to simplifying the coordination problem upon complete ankle immobilization. In this section, we first discuss the findings for complete ankle immobility and then explain how these findings may inform the understanding of the experimentally observed increase in hip joint AMPO.

As explained in the Introduction, alterations in cycling kinematics – and the resulting changes in MTC length and velocity – are inherent to immobilizing the ankle joint, and will inevitably affect muscle AMPO. The magnitude and direction of change in muscle AMPO can differ substantially among muscles, as they depend on whether the changes in MTC length and velocity move the muscle towards or away from the optimum of its force-length and power-velocity relationships. For the mono-articular ankle joint muscles, however, the effect of complete ankle immobility is unambiguous: their AMPO is eliminated entirely because their MTC velocity becomes zero. AMPO of ILI, on the other hand, increased substantially.

Ankle immobility may affect muscle AMPO not only by alterations in cycling kinematics but also by alterations in muscle excitation by simplifying a coordination problem. Simplifying the coordination problem without altering the cycling kinematics (as in PRES-MOB) implies that muscle AMPO should remain unchanged or, almost certainly, increase. Indeed, we found that simplifying the coordination problem increased the AMPO generated by all muscles.

In contrast to what was observed for FES cycling^7^, the increases in muscle AMPO with simplifying the coordination problem were not necessarily achieved by increases in the amount of muscle excitation. In fact, for most muscles (namely: TIB, SOL, VAS, HAMm and GLU), we found a decrease in the amount of muscle excitation during lengthening and thereby a reduction in the amount of negative muscle AMPO. In general, simplifying the coordination problem enables muscles to fully tune their excitation for generating maximal AMPO. This may result in an increase in the amount of muscle excitation (and a corresponding increase in positive muscle AMPO) or a decrease in the amount of muscle excitation (and a corresponding decrease in negative muscle AMPO).

We found the largest increases in AMPO for the mono-articular ankle joint muscles upon simplifying the coordination problem. In cycling with ankle mobility, it has been suggested that the ankle plantar flexors play a crucial role in delivering the energy generated by the proximal muscles to the crank^19^. Specifically, the ankle plantar flexors have been proposed to stiffen the ankle joint during the downstroke to prevent the energy generated by the proximal hip and knee extensors from remaining in the thigh and shank – resulting in knee overextension and large ankle dorsiflexion – but instead reach the crank and thereby increase AMPO^19^. Based on this rationale, the muscle forces from the ankle plantar flexors (and presumably the ankle dorsiflexors during the upstroke) primarily serve to generate the optimal cycling kinematics rather than generating their maximal muscle AMPO. Hence, simplifying the coordination problem may remove an influential constraint for the mono-articular ankle joint muscles, explaining their drastic increase in muscle AMPO.

Altering the cycling kinematics and simplifying the coordination problem upon complete ankle immobilization did not affect maximal AMPO to an equal extent. While simplifying the coordination problem increased the AMPO generated by all muscles, this increase was rather small for the muscles spanning the knee and/or hip joint (4 W increase in total per leg, including GAS). For the mono-articular ankle joint muscles, this increase was much larger (18 W increase in total per leg). However, this increase was completely lost when considering the effects of altering the cycling kinematics. Furthermore, altering the cycling kinematics increased the AMPO by the muscles spanning the knee and/or hip joint to a much larger extent (25 W increase in total per leg, including GAS). Thus, in the present modelling approach, the impact of complete ankle immobility on maximal AMPO can largely be attributed to the altered cycling kinematics, with the simplification of the coordination problem making a consistent but minor contribution.

The impact of complete ankle immobility on maximal AMPO – and the relative contribution of altering the cycling kinematics and simplifying the coordination problem – is sensitive for various model parameters and bicycle settings, and we found that this is also the reason why our findings differ in certain respects from those of the FES cycling study^7^. However, varying these parameters and settings in a realistic range for para-cycling hardly affected our findings qualitatively, making the qualitative outcome of our study robust to these modelling choices (see Supplementary Material, Sensitivity of the impact of ankle immobility to model parameters and bicycle settings).

When cycling with AFO, both the alterations in cycling kinematics and the simplification of the coordination problem are less pronounced than with complete ankle immobility. Similar to cycling without AFO, muscle forces determine the ankle joint motion during cycling with AFO. However, because the AFO increases the stiffness around the ankle joint, the same muscle forces result in less ankle joint motion. This enables muscle forces to be more geared towards generating maximal AMPO. Consequently, the proximal hip and knee extensors can generate greater forces while still preventing knee overextension and large ankle dorsiflexion. In other words, the coordination problem is simplified but to a lesser extent than with complete ankle immobility. In combination with the less pronounced alterations in cycling kinematics, this explains why the muscle AMPO for AFO-IMMOB was larger than for FULL-MOB and lower than for FULL-IMMOB for almost all muscles. By damping ankle joint motion, the AFO produced negative AMPO that entirely offset the larger muscle AMPO for AFO-IMMOB than for FULL-IMMOB. As a result, maximal AMPO for AFO-IMMOB was nearly identical to that for FULL-IMMOB. We found that this offset was not specific to the AFO parameters selected here. For all 33 AFO parameter combinations tested, ankle joint ROM ranged between 7-19° with a corresponding relative maximal AMPO of 93-96%. For all but one of the combinations, the muscle AMPO was larger than that of FULL-IMMOB. For 24 of these combinations, the AMPO by the AFO more than offset this larger muscle AMPO. Overall, the impact of AFO-imposed ankle immobility and that of complete ankle immobility on maximal AMPO were remarkably similar.

Given our modelling findings, we can try to understand the experimentally observed increase in hip joint AMPO upon wearing AFOs. Assuming that the participants were able to adapt their muscle excitations optimally, simplifying the coordination problem must have (slightly) increased the AMPO of the muscles spanning the knee and/or hip joint, which may have shown experimentally as increased hip joint AMPO. The impact of the alterations in cycling kinematics on muscle AMPO depends on the cyclist’s musculoskeletal properties (see Supplementary Material, Sensitivity of the impact of ankle immobility to model parameters and bicycle settings). According to our model, the kinematic changes due to wearing AFOs caused a relatively large net increase in AMPO of the muscles spanning the knee and/or hip joint. Thus, the observed increase in hip joint AMPO can be attributed more to the altered cycling kinematics than to the simplified coordination problem.

## Perspective

The International Paralympic Committee mandates the development of evidence-based classification systems for Paralympic sports^1,2^. In these systems, athletes should compete in classes based on the impact of their impairment on the ability to execute the specific tasks and activities fundamental to the relevant sport^1,2^. Investigating this impact is challenging due to the small number and heterogeneity of para-athletes and the limited feasibility of experimentally imposing impairments in non-disabled athletes. Forward dynamics musculoskeletal modelling offers a way to overcome these challenges. If the musculoskeletal consequences of an impairment are known, this approach can predict the impact on sports performance of any impairment. In the context of para-cycling, we showed that this modelling approach adequately predicted experimental cycling and provided mechanistic insights into the impact of ankle immobility on sprint cycling performance. These findings highlight the potential of forward dynamics musculoskeletal modelling to contribute to developing an evidence-based para-cycling classification system.

## Supporting information

Sensitivity of the impact of ankle immobility to model parameters and bicycle settings

Animation of cycling kinematics, pedal forces and STIM

## Acknowledgements

This research was conducted with support from the Union Cycliste Internationale (UCI). The funding body was not involved in the study’s design, data analysis, interpretation of the findings, or in the writing and publication of this manuscript.

## Data availability statement

The model solutions and all processed data, together with the analysis code, are available in the Zenodo repository: doi:10.5281/zenodo.25303596

## Supplementary figures and table

**Figure S1.**
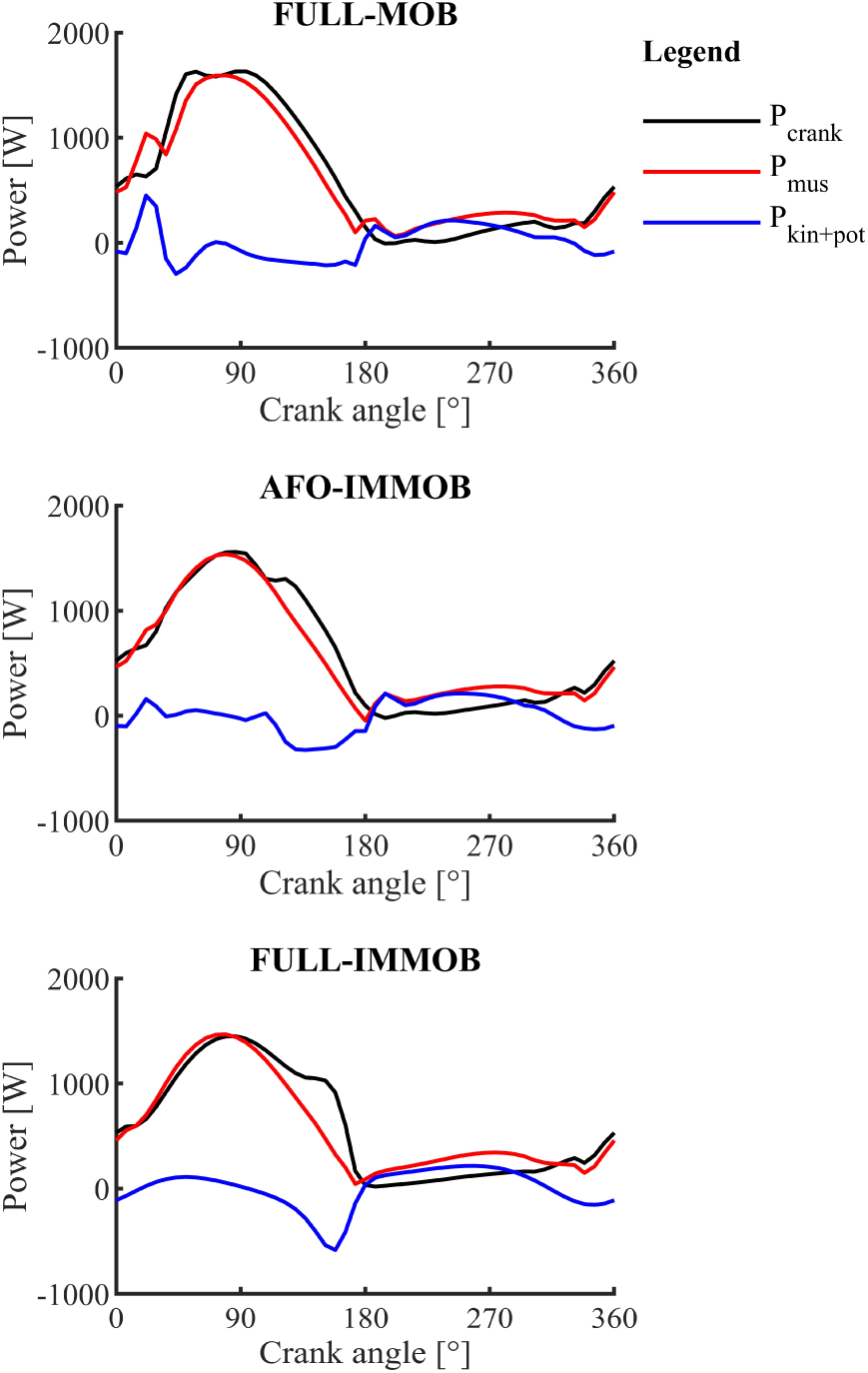
The mechanical power output (P_crank_), muscle power (P_mus_) and the sum of the rate of change in kinetic and potential energy (P_kin+pot_) against crank angle. Note that P_crank_ = P_mus_ – P_kin+pot_. FULL-MOB, model with full ankle mobility; AFO-IMMOB, model with AFO-imposed ankle immobility; FULL-IMMOB, model with complete ankle immobility.

**Figure S2.**
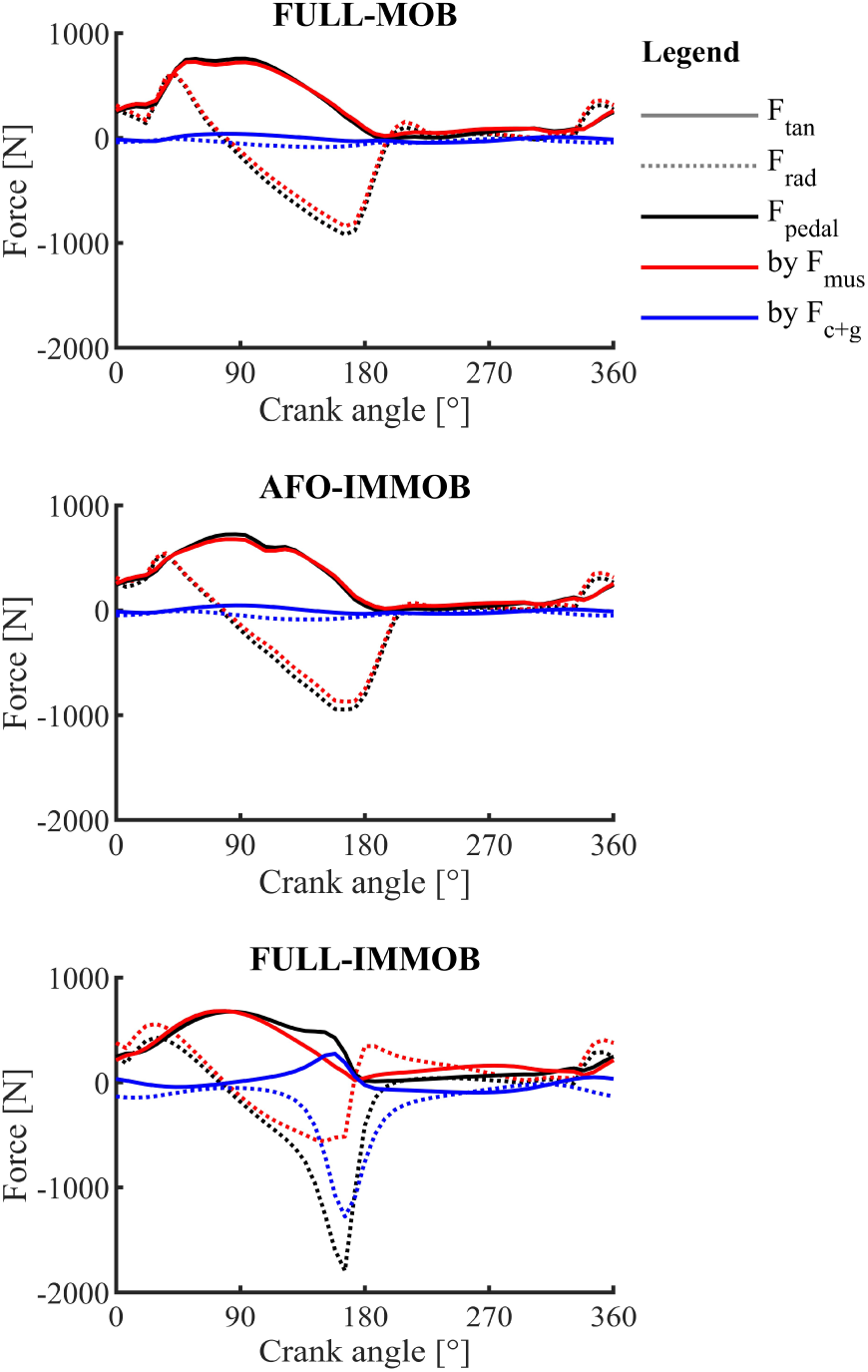
The contribution of the muscle forces (F_mus_) and the sum of the Coriolis and gravitational forces (F_c+g_) to the tangential (F_tan_) and radial (F_rad_) pedal forces against crank angle. FULL-MOB, model with full ankle mobility; AFO-IMMOB, model with AFO-imposed ankle immobility; FULL-IMMOB, model with complete ankle immobility.

**Figure S3.**
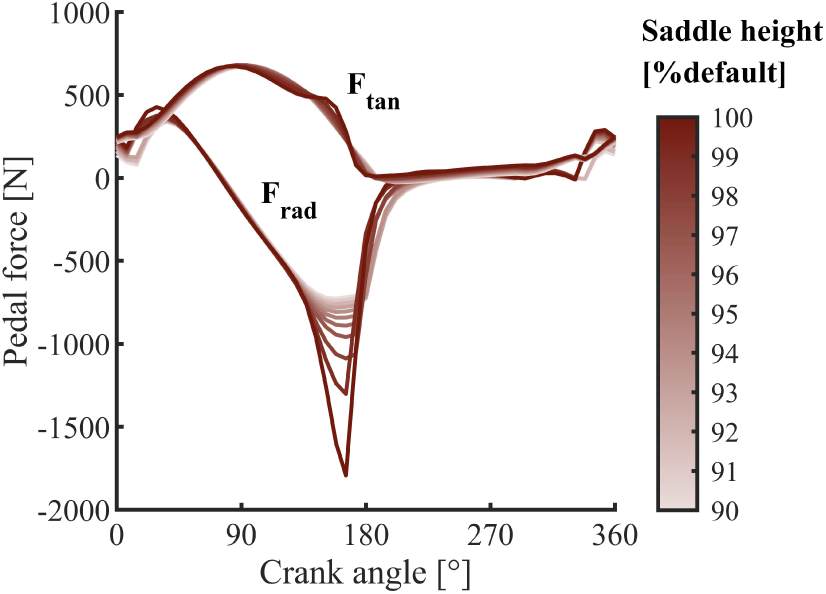
The effect of saddle height on the tangential (F_tan_) and radial (F_rad_) pedal forces against crank angle for the model with complete ankle immobility (FULL-IMMOB).

**Figure S4.**
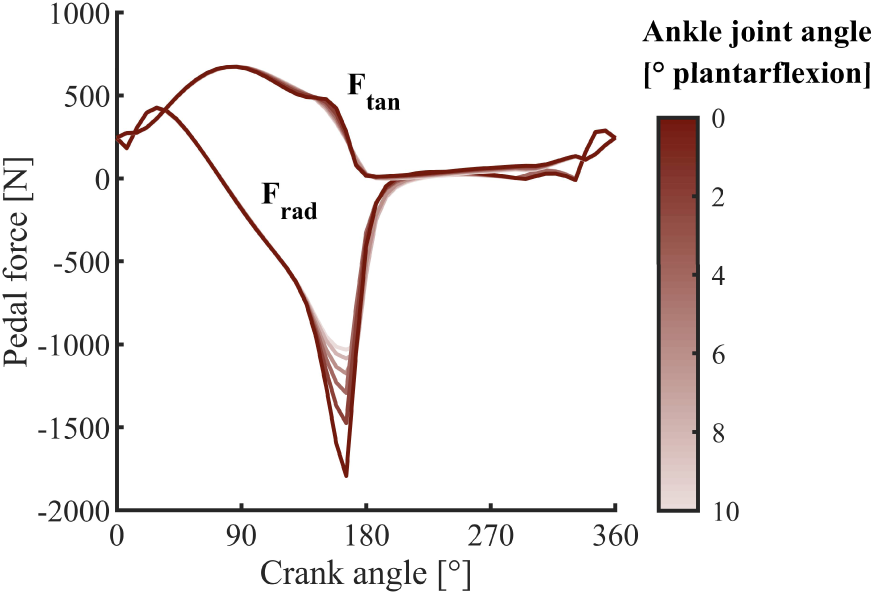
The effect of immobilized ankle joint angle on the tangential (F_tan_) and radial (F_rad_) pedal forces against crank angle for the model with complete ankle immobility (FULL-IMMOB).

**Figure S5.**
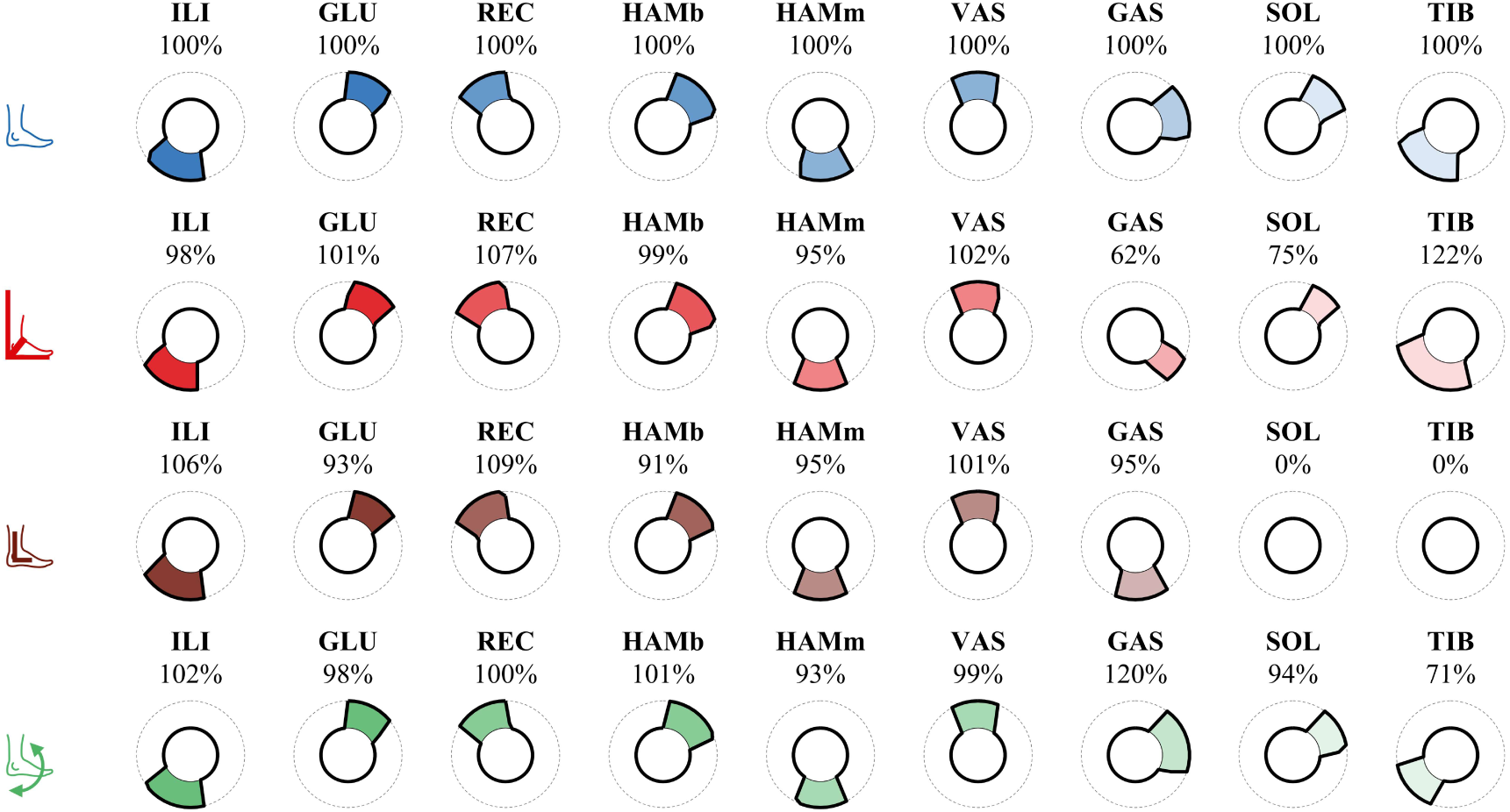
The impact of ankle immobility on the amount of muscle excitation. Bold black lines with coloured fillings show STIM against crank angle for each muscle. Thin black circles represent STIM being fully off. Dashed grey circles represent STIM being fully on. Values indicate the amount of muscle excitation relative to that with full ankle mobility (FULL-MOB). ILI, m. iliopsoas; GLU, m. gluteus maximus; REC, m. rectus femoris; HAMb, the bi-articular hamstring; HAMm, the mono-articular hamstring; VAS, mm. vastii; GAS, m. gastrocnemius; SOL, m. soleus; TIB, m. tibialis anterior.

**Table S1.**
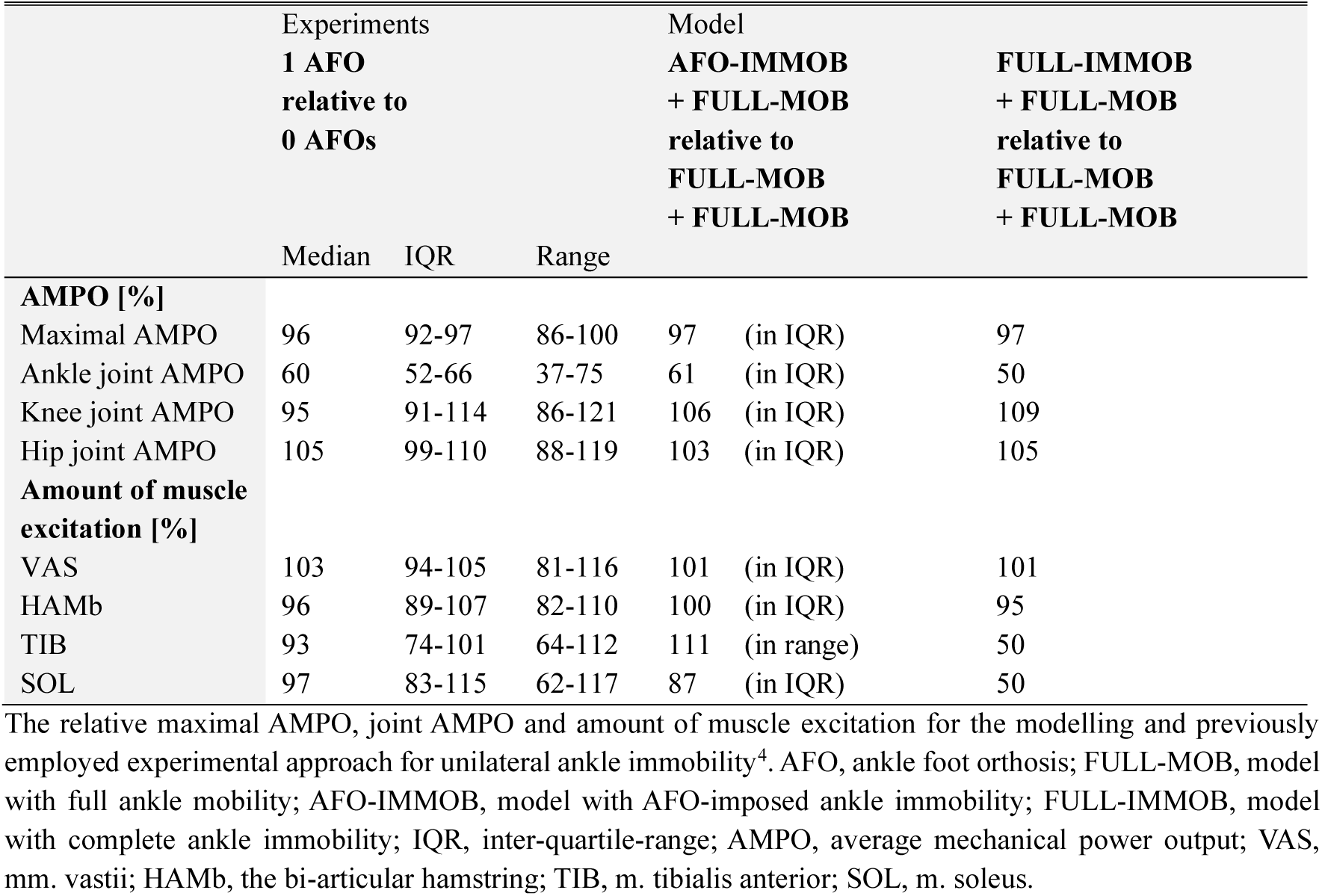
Modelling compared to experimental approach.

|  | Experiments |  |  | Model |  |  |
|  | **1 AFO<br>relative to<br>0 AFOs** |  |  | **AFO-IMMOB<br>+ FULL-MOB<br>relative to<br>FULL-MOB<br>+ FULL-MOB** |  | **FULL-IMMOB<br>+ FULL-MOB<br>relative to<br>FULL-MOB<br>+ FULL-MOB** |
|  | Median | IQR | Range |  |  |  |
|---|---|---|---|---|---|---|
| **AMPO [%]** |  |  |  |  |  |  |
| Maximal AMPO | 96 | 92-97 | 86-100 | 97 | (in IQR) | 97 |
| Ankle joint AMPO | 60 | 52-66 | 37-75 | 61 | (in IQR) | 50 |
| Knee joint AMPO | 95 | 91-114 | 86-121 | 106 | (in IQR) | 109 |
| Hip joint AMPO | 105 | 99-110 | 88-119 | 103 | (in IQR) | 105 |
| **Amount of muscle excitation [%]** |  |  |  |  |  |  |
| VAS | 103 | 94-105 | 81-116 | 101 | (in IQR) | 101 |
| HAMb | 96 | 89-107 | 82-110 | 100 | (in IQR) | 95 |
| TIB | 93 | 74-101 | 64-112 | 111 | (in range) | 50 |
| SOL | 97 | 83-115 | 62-117 | 87 | (in IQR) | 50 |

The relative maximal AMPO, joint AMPO and amount of muscle excitation for the modelling and previously employed experimental approach for unilateral ankle immobility<sup>4</sup>. AFO, ankle foot orthosis; FULL-MOB, model with full ankle mobility; AFO-IMMOB, model with AFO-imposed ankle immobility; FULL-IMMOB, model with complete ankle immobility; IQR, inter-quartile-range; AMPO, average mechanical power output; VAS, mm. vastii; HAMb, the bi-articular hamstring; TIB, m. tibialis anterior; SOL, m. soleus.

