## Supplementary material for "The impact of ankle immobility on sprint cycling performance: A musculoskeletal modelling approach to para-cycling classification research": Sensitivity of the impact of ankle immobility to model parameters and bicycle settings

The impact of ankle immobility on maximal AMPO depends on various model parameters and bicycle settings. That is because these parameters and settings can affect three factors: 1) the decrease in AMPO by the mono-articular ankle joint muscles with ankle immobility, 2) the change in AMPO by the muscles spanning the knee and/or hip joint (including GAS) due to alterations in cycling kinematics with ankle immobility, and 3) the increase in this AMPO due to alterations in muscle excitation by simplifying the coordination problem with ankle immobility.

When varying various parameters and settings in an approximately realistic range, we found that maximal AMPO with complete ankle immobility (FULL-IMMOB) ranged between 92-103% of that with full ankle mobility (FULL-MOB; see Fig. A1). In addition to the decrease in AMPO by the mono-articular ankle joint muscles (see black bars in Fig. A2) and the increase in AMPO by the muscles spanning the knee and/or hip joint by simplifying the coordination problem (see red bars in Fig. A2), the alterations in cycling kinematics with complete ankle immobility consistently caused a net increase in AMPO by the muscles spanning the knee and/or hip joint (see blue bars in Fig. A2). When considering absolute values, this variation in parameters and settings mostly affected the decrease in AMPO by the mono-articular ankle joint muscles and the net increase in AMPO by the other muscles due to alterations in cycling kinematics. Only when decreasing the value of A0 for SOL, we found a substantially larger increase in AMPO by the muscles spanning the knee and/or hip joint due to simplifying the coordination problem. With full ankle mobility, this A0 caused SOL to be active at a short CE length (on the ascending limb of the force-length relationship), which resulted in a low force and thereby low AMPO generated by SOL (as can be verified in Fig. A2 by the minor decrease in AMPO by the mono-articular ankle joint muscles upon complete ankle immobilization). This low force by SOL caused an influential constraint on muscle excitation for the other muscles, resulting in a low AMPO by these muscles. Simplifying the coordination problem with complete ankle immobilization removed this constraint and enabled a large increase in AMPO for the muscles spanning the knee and/or hip joint. In fact, when A0 of SOL was 90% from default, maximal AMPO with complete ankle immobility was larger than that with full ankle mobility (see Fig. A1). In general, although the impact of complete ankle immobility on maximal AMPO is sensitive for various model parameters and bicycle settings, varying these parameters and settings in an approximately realistic range hardly affected our findings qualitatively: the increase in AMPO by the muscles spanning the knee and/or hip joint upon

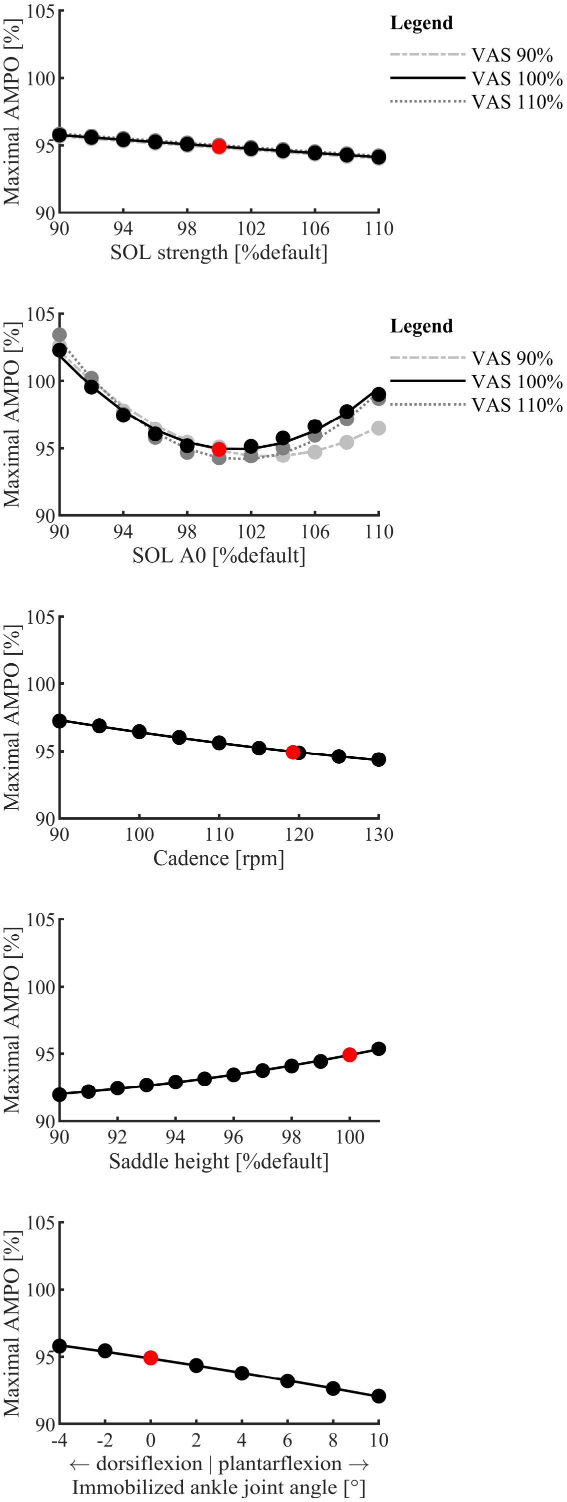


**Figure A1.** The sensitivity of the impact of complete ankle immobility to model parameters and bicycle settings. The graphs show the maximal AMPO with complete ankle immobility relative to that with full ankle mobility. Red dots indicate the findings for the default settings. AMPO, average mechanical power output; SOL, m. soleus; VAS, mm. vastii.

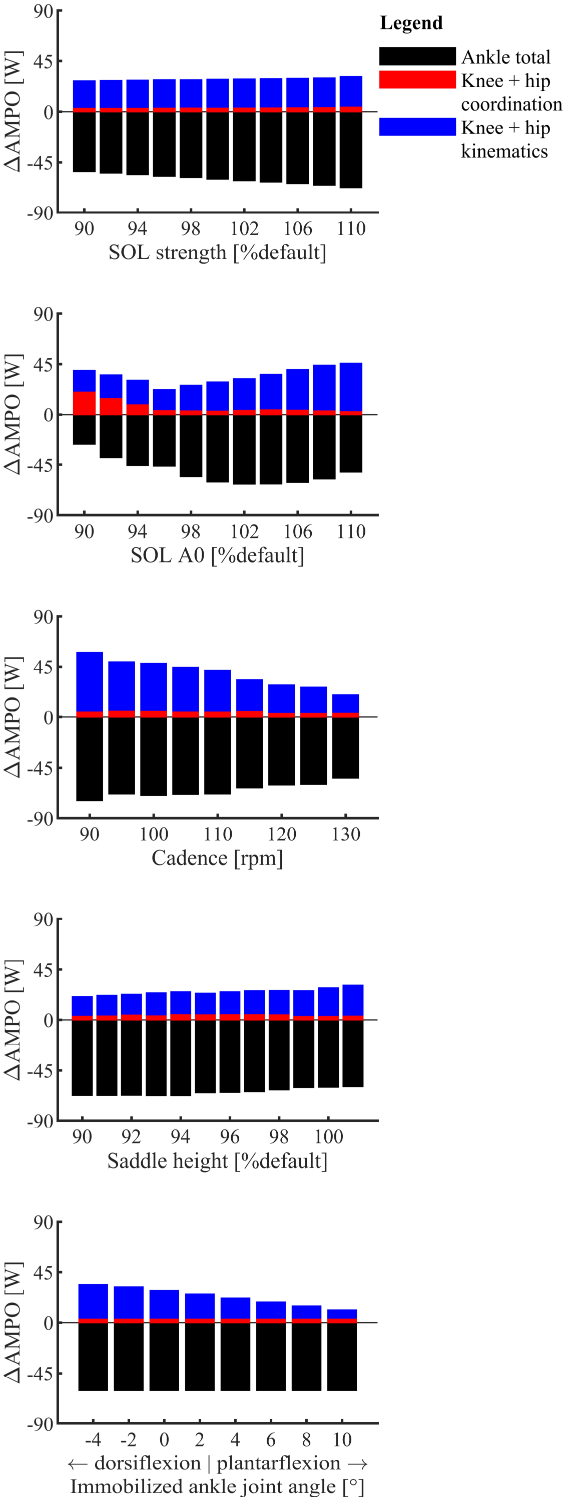


**Figure A2.** The decrease in AMPO by the mono-articular ankle joint muscles (black), the change in AMPO by the muscles spanning the knee and/or hip joint (including GAS) due to alterations in cycling kinematics (blue), and the increase in this AMPO due to alterations in muscle excitation by simplifying the coordination problem (red) with complete ankle immobility for different model parameters and bicycle settings. Values are for one leg. Multiply these by two to get the values for two-legged cycling.

complete ankle immobilization is largely the consequence of alterations in cycling kinematics, with the simplification of the coordination problem making a consistent but minor contribution.

### *Para-cycling versus FES cycling*

The sensitivity of the impact of ankle immobility on maximal AMPO for model parameters and bicycle settings explained that our findings were drastically different from those reported by the FES cycling modelling study, where relative maximal AMPO increased to 111% with complete ankle immobilization (with full ankle mobility: 63 W; with complete ankle immobility: 70 W)[7]. Namely, by evaluating a model that contained all (available) model parameters and bicycle settings used in the FES cycling study, we were able to reproduce its findings: the relative maximal AMPO was 108% (with full ankle mobility: 66 W; with complete ankle immobility: 72 W; see *FES* in Fig. A3a). In accordance with the FES cycling

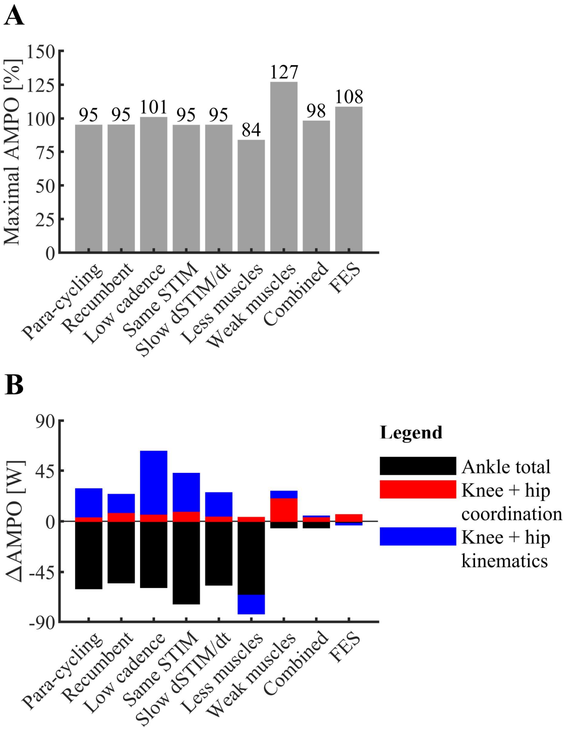


**Figure A3.** The impact of complete ankle immobility in para-cycling and FES cycling. (A) Maximal AMPO with complete ankle immobility relative to that with full ankle mobility for different models. *Para-cycling* specifies our default model. *Recumbent*, *low cadence*, *same STIM*, *slow dSTIM/dt*, *less muscles*, and *weak muscles* specify models wherein one of the six FES parameters and settings mentioned in this appendix was included in the default model. *Combined* specifies a model wherein all six FES parameters and settings were included in the default model. *FES* specifies a model containing all (available) parameters and settings used in the FES cycling study[7]. (B) The decrease in AMPO by the mono-articular ankle joint muscles (black), the change in AMPO by the muscles spanning the knee and/or hip joint (including GAS) due to alterations in cycling kinematics (blue), and the increase in this AMPO due to alterations in muscle excitation by simplifying the coordination problem (red) with complete ankle immobility for the different models. Values are for one leg. Multiply these by two to get the values for two-legged cycling.

study, the increase in maximal AMPO with complete ankle immobilization originated entirely from simplifying the coordination problem (see *FES* in Fig. A3b).

The FES cycling model differed in numerous parameters and settings from our para-cycling model. For instance, the FES cycling model had:

1. a recumbent position. Seat tube angle was 170°, where the trunk had a recline angle of 45° and saddle height was such that the minimal knee joint angle was 35°.
2. a low cadence (45 rpm).
3. some muscles that received the same STIM. This was the case for REC and VAS and for GAS and SOL.
4. a low rate of change in STIM. STIM required 20° of crank rotation to gradually change from 0 to 100%.
5. less muscles. With full ankle mobility, the muscles included were TIB, SOL, GAS, VAS, REC, GLU and HAMb (hence no HAMm and ILI compared to our para-cycling model). With ankle immobility, the muscles included were VAS, REC, GLU and HAMb.
6. weak muscles (17% of a non-disabled model).

Trying to understand which parameters and settings underlid the different findings for para-cycling and FES cycling, we investigated models wherein the six parameters and settings described above were individually included in the para-cycling model. We also included a *combined* model wherein all six parameters and settings were simultaneously included.

We found that the large increase in AMPO by the simplification of the coordination problem in FES cycling is likely explained by the weak muscles. The *weak muscles* model showed a large increase in this AMPO (see Fig. A3b). As for low values of A0 for SOL, the muscle weakness resulted in low force by SOL, which caused an influential constraint in muscle excitation for the other (also weakened) muscles. Upon complete ankle immobilization, this constraint was removed by simplifying the coordination problem, enabling large increases in AMPO for the muscles spanning the knee and/or hip joint.

For FES cycling, the alterations in cycling kinematics caused a net decrease in AMPO by the muscles spanning the knee and/or hip joint. We found that this was likely related to the exclusion of ILI. Exclusion of ILI (and HAMm) in the *less muscles* model similarly caused a net decrease in this AMPO (see Fig. A3b). Furthermore, AMPO by ILI increased substantially as a consequence of the alterations in cycling kinematics upon complete ankle immobilization in our para-cycling model, and this increase contributed largely to the net increase in AMPO by the muscles spanning the knee and/or hip joint. After all, these findings show that the differences in model parameters and bicycle settings explain the drastically different findings reported previously for FES cycling and reported currently for para-cycling.
